# Neutrophils support brown adipose tissue function in the cold

**DOI:** 10.64898/2026.12.03.770604

**Authors:** Samantha J. Krysa, Jacob S. Bedia, Frederik Denorme, Wentong Jia, Dongliang Lu, John R. Moley, Rocky Giwa, Stella Varnum, Sarah R. Coffey, Jasmine M. Wright, Rachael L. Field, Rachel Walsdorf, Nicholas C. Borcherding, Monika Bambouskova, Kimberly Martinod, Robert A. Campbell, Irfan J. Lodhi, Christina L. Stallings, Jonathan R. Brestoff

**Affiliations:** Department of Pathology and Immunology, Washington University School of Medicine, St Louis, MO, USA; Department of Emergency Medicine, Washington University School of Medicine, St Louis, MO, USA; Department of Medicine, Washington University School of Medicine, St Louis, MO, USA; Aab Cardiovascular Research Institute, Department of Medicine, University of Rochester School of Medicine & Dentistry, Rochester, NY, USA; Department of Molecular Microbiology, Washington University School of Medicine, St Louis, MO, USA

**Keywords:** brown adipocytes, adipocyte, thermogenesis, adipose tissue, intercellular mitochondria transfer, ether lipids, neutrophil, neutrophil extracellular traps, NETs

## Abstract

Neutrophils are innate immune cells that patrol nearly all tissues as a first-line defense against invading microorganisms^1–4^. Since the 1950s, low blood neutrophil numbers have also been linked to hypothermia for unclear reasons^5,6^. Here, we demonstrate that neutrophils are the most abundant immune cell in brown adipose tissue (BAT), where they undergo dramatic transcriptional and metabolic reprogramming to acquire a BAT-specific functional state. Neutrophils rapidly migrate from blood into BAT in response to cold stress and are required for maintenance of ether lipid levels in BAT, optimal adaptive thermogenesis, defense of core body temperature, and survival. As neutrophils infiltrate into BAT, they sense mitochondria released by thermogenically stressed brown adipocytes and form neutrophil extracellular traps (NETs). Genetic disruption of mitochondrial metabolism or ether lipid synthesis specifically in neutrophils or impairment of NET formation in BAT severely compromises cold defense and leads to hypothermia. These findings suggest that neutrophils undergo tissue-specific immunometabolic reprogramming in BAT and are critical for BAT homeostasis and physiologic adaptation to cold environments.

## Introduction

Neutrophils are first-responder innate immune cells that are essential for host-defense against microorganisms by rapidly neutralizing pathogens via phagocytosis and facilitating subsequent tissue injury repair^1,2,7,8^. In the absence of inflammatory stimuli, neutrophils migrate from the bone marrow into the blood before infiltrating and patrolling tissues^9,10^, where they perform a wide range of tissue-specific functions, as has been described in the eye, liver, lung, skin, white adipose tissue (WAT), and various other sites^10–15^. In WAT, neutrophils were recently shown to promote lipid storage in sympathetically activated white adipocytes^15^, findings that are consistent with prior studies linking neutrophil elastase expression to WAT inflammation and glucose intolerance in obesity^16^. Although neutrophils have been reported to be present in brown adipose tissue (BAT)^17,18^, a thermogenic organ that performs adaptive thermogenesis in response to cold environmental temperatures to defend core body temperature in humans and mice^19–24^, the function of neutrophils in BAT is unknown.

### Neutrophils are the most abundant immune cell in BAT

We first comprehensively characterized the innate and adaptive immune cell compositions of gonadal white adipose tissue (gWAT), inguinal white adipose tissue (iWAT), and BAT using high-dimensional spectral flow cytometry. These analyses revealed that neutrophils are the most abundant immune cell in BAT, outnumbering macrophages (**Fig 1a-d, Extended Data Figure 1a-b**), a cell type known to restrain BAT activation by importing and degrading catecholamines^25,26^. Neutrophil abundance in BAT was similar in males and females (**Fig 1e).** Histological analyses demonstrated that neutrophils isolated from blood and BAT had comparable cellular morphologies, including multilocular nuclei that are characteristic of neutrophils (**Fig 1f**).

**Figure 1.**
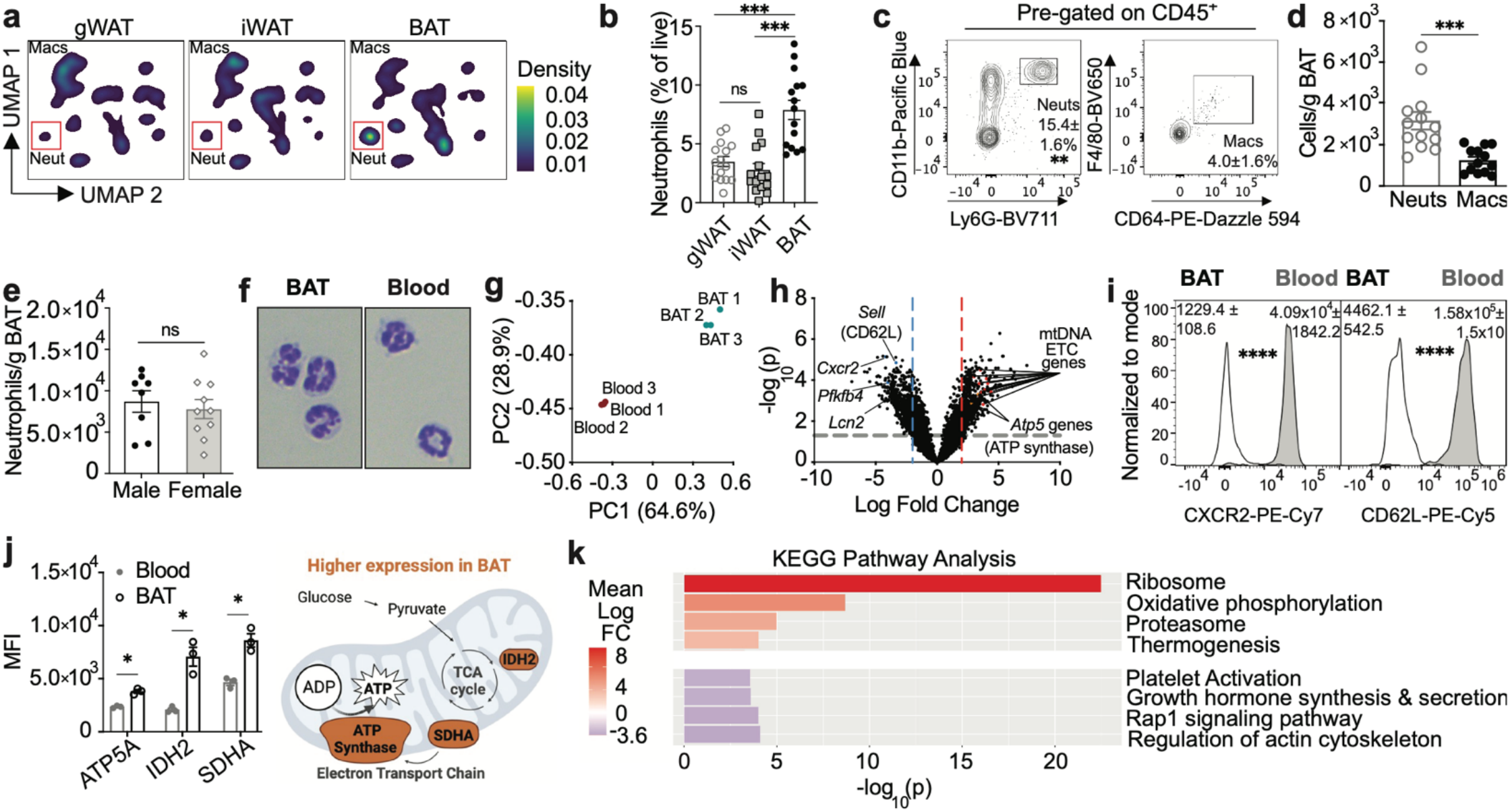
Neutrophils are the most abundant immune cell in BAT. **(a)** White [gonadal (g)WAT], beige [inguinal (i)WAT], and brown (BAT) fat were analyzed using 29-color high-dimensional spectral flow cytometry, with UMAP clustering of cells shown as density plots. Neutrophils (Neuts) and macrophages (Macs) are highlighted. **(b)** Flow cytometric measurement of CD45^+^Ly6G^+^CD11b^+^ neutrophils in BAT, gWAT and iWAT, n=9. **(c)** Conventional flow cytometry plots with percentages of BAT immune cells that are neutrophils (left) or macrophages (right). **(d)** Numbers of neutrophils and macrophages per gram of BAT, n=13. **(e)** Numbers of neutrophils per gram of BAT in female (n=10) and male (n=8) mice. **(f-h, k)** Neutrophils (Ly6G^+^CD11b^+^) were sort-purified from BAT and blood for HEMA 3 staining and light microscopy analysis (f) and bulk RNA sequencing analyses (g-h, k). **(g)** Principal Component (PC) Analysis and **(h)** volcano plot showing significantly differentially expressed genes that are up or down at least 2-fold in BAT *vs* blood neutrophils. BAT neutrophils exhibit higher expression of mtDNA-encoded genes involved in the electron transport chain (ETC) and nuclear-encoded genes involved in ATP synthesis, n=10 mice pooled per biological replicate (n=3/tissue). **(i)** Flow cytometric measurement of CXCR2 and CD62L expression on BAT *vs* blood neutrophils, n=9. **(j)** MetFlow was used to measure metabolic enzyme expression in neutrophils in blood *vs* BAT, with n=3-5 mice pooled for each biological replicate (n=3/tissue). ATP Synthase subunit ATP5A, Isocitrate dehydrogenase 2 (IDH2), and Succinate dehydrogenase A (SDHA) are shown. **(k)** KEGG pathway analysis of the top upregulated and downregulated pathways in BAT neutrophils, compared to blood neutrophils. One-way ANOVA with Tukey’s post-hoc test (b), Student’s *t*-test (c-e, i) or multiple Student’s *t*-tests (j), *p<0.05, **p<0.01, ***p<0.001, ****p<0.0001, ns=not significant.

We next sort-purified neutrophils from BAT and blood (pooled from n=10 mice per sample to improve yield) for RNA sequencing, which revealed that BAT neutrophils exhibit a strikingly distinct transcriptional profile compared to blood neutrophils (**Fig 1g**). Notably, BAT neutrophils exhibited downregulation of genes associated with migration, CD62L (*Sell)* and CXCR2 (*Cxcr2*), (**Fig 1h**), which was validated at the protein level by flow cytometry (**Fig 1i**). Downregulation of CD62L and CXCR2 has been observed in neutrophils after immigration into other tissues^27^. Neutrophil gelatinase-associated lipocalin (*Lcn2*), a protein previously shown to have anti-thermogenic effects^28^, was also downregulated in BAT neutrophils (**Fig 1h**).

Neutrophils in blood are known to be highly dependent on glycolysis^29–31^. Interestingly, RNA sequencing analyses indicated that BAT neutrophils had downregulated expression of glycolysis-associated genes (*pfkfb4*) and upregulated expression of 11 out of 13 mitochondrial (mt)DNA-encoded protein-coding genes, including genes associated with oxidative phosphorylation (**Fig 1h**). Consistent with these transcriptional data, MetFlow analyses confirmed that BAT neutrophils had higher protein expression of the metabolic enzymes IDH2, SDHA, and ATP5A, which are involved in the tricarboxylic acid (TCA) cycle and oxidative phosphorylation, compared to their counterparts in blood (**Fig 1j**). Indeed, KEGG pathway analysis revealed that genes associated with oxidative phosphorylation and thermogenesis genes were enriched in BAT versus blood neutrophils (**Fig 1k**). These data demonstrate that neutrophils undergo dramatic transcriptional and metabolic reprogramming in BAT.

### Neutrophils accumulate in BAT in response to cold stress and are required for normal BAT function

To investigate whether neutrophil infiltration of BAT is affected by cold environmental temperatures, we housed wildtype mice in the cold (5°C) or at room temperature (RT). Neutrophil frequencies (**Fig 2a**) and numbers (**Fig 2b**) in BAT were increased at 5°C compared to RT, while the frequencies of αβ T cells, B cells, eosinophils, natural killer (NK) cells, macrophages, dendritic cells (DCs), group 2 innate lymphoid cells (ILC2s), monocytes, and γδ T cells remained largely unchanged (**Extended Data Fig 2a**). This finding was notable because γδ T cells support thermogenesis by promoting sympathetic innervation^32^, and eosinophils^33^, macrophages^25,26,34,35^, and ILC2s^36^ contribute to beige and/or brown adipocyte activation through various mechanisms. Furthermore, neutrophils were selectively increased in BAT in response to cold exposure, an effect that was not observed in the gWAT, iWAT, or spleen (**Fig 2b**). This response was associated with a concomitant decrease in neutrophils in the blood (**Fig 2c**). Conversely, mice housed at thermoneutrality (30°C) to alleviate the mild cold stress that they experience at RT exhibited a decrease in BAT neutrophil abundance (**Fig 2d-e**). The relative abundance of neutrophils in BAT, expressed as a percentage of live cells in the stromal vascular fraction, was strongly negatively correlated with environmental temperature (R^2^=0.9955) (**Fig 2f**), suggesting that neutrophil recruitment into BAT may be tightly linked to the degree of cold stress in mice.

**Figure 2.**
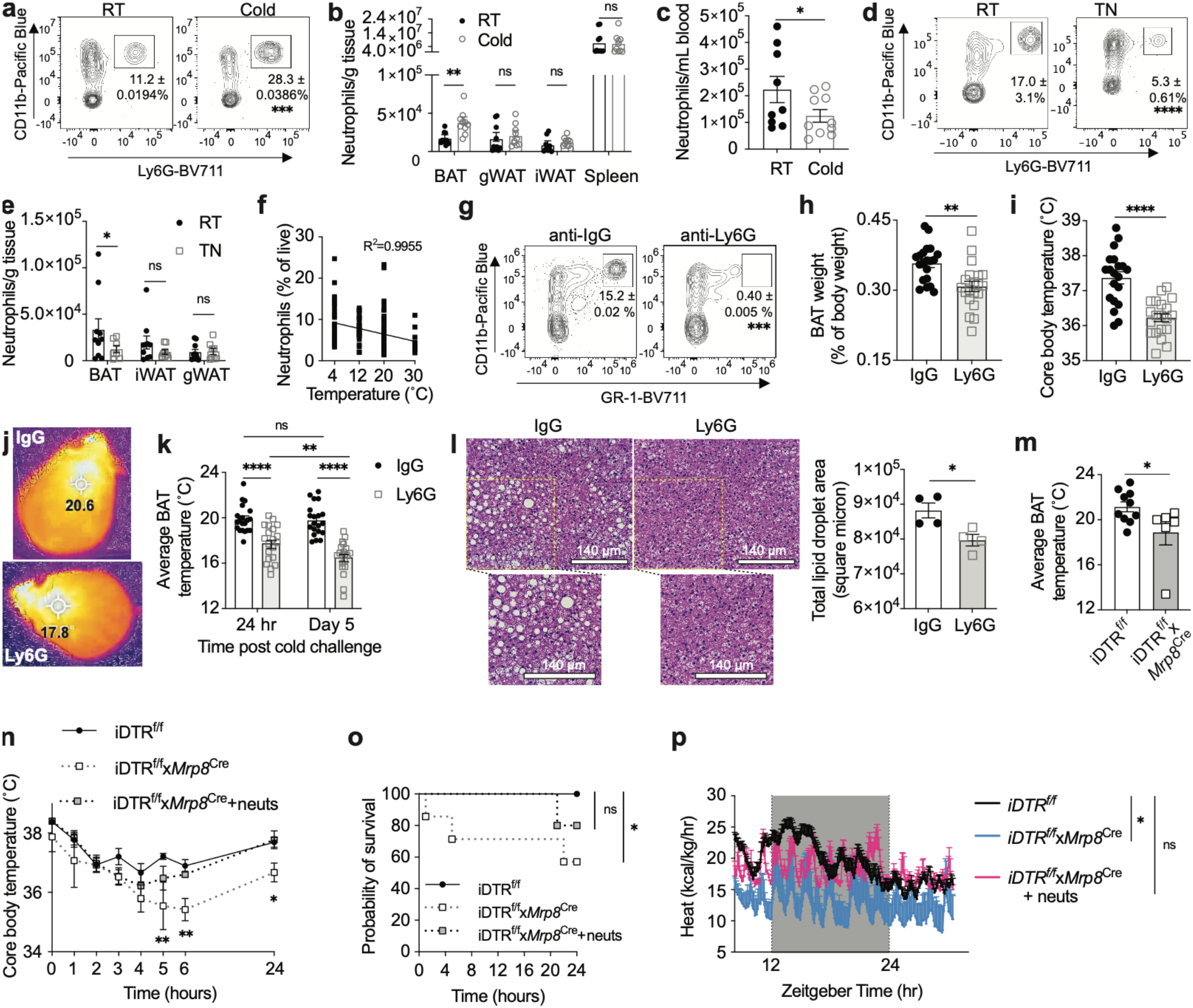
Neutrophils are required for BAT function in the cold. **(a)** Flow cytometry plots showing percentage of BAT immune cells that are neutrophils in wildtype (WT) mice housed at room temperature (RT) *vs* cold exposure (5°C) for 24 hr, pre-gated on live CD45^+^ cells. **(b)** Neutrophils per gram of BAT, gWAT, iWAT or spleen at RT (n=6) *vs* cold (n=6). **(c)** Neutrophils per mL of blood at RT (n=9) *vs* cold (n=10). **(d)** Flow cytometry plots showing percentage of BAT immune cells that are neutrophils from WT mice housed at RT (n=10) *vs* thermoneutrality (TN, n=8) (30°C) for 5 days, pre-gated on live CD45^+^ cells. **(e)** Neutrophils per gram of BAT, iWAT or gWAT at RT (n=10) *vs* TN (n=8). **(f)** Neutrophil numbers (% of live cells) correlated with temperature, n=11-41/condition, simple linear regression. **(g-l)** WT mice were treated with anti-Ly6G antibody to deplete neutrophils (n=20) or a non-specific IgG isotype control (n=20) the day before and each day after cold exposure for 5 days. **(g)** Flow cytometry plots showing successful depletion of neutrophils in BAT, pre-gated on live CD45^+^ cells. As the anti-Ly6G-depleting antibody can block Ly6G staining, neutrophils are defined as CD11b^+^ GR1^hi^. **(h)** BAT weight (% of body weight) 5 days after cold challenge, **(i)** core body temperature 96 hr after cold challenge, **(j)** representative FLIR thermal images of BAT surface temperature at 24 hr, **(k)** average BAT surface temperature at 24 hr and day 5 of cold challenge, and **(l)** representative hematoxylin and eosin staining images of BAT 24 hr after cold challenge (scale bar=140 µm) with quantification of total lipid droplet area in IgG-treated (n=4) and Ly6G-treated (n=4) mice. **(m)** Average BAT surface temperature of mice with (*iDTR*^f/f^*Mrp8*^Cre^, n=6) or without (*iDTR*^f/f^, n=10) diphtheria toxin-mediated neutrophil depletion after 6 hr of cold exposure. *iDTR*^f/f^ mice are WT-equivalent negative controls. **(n-o)** WT neutrophils (2.5x10^6^) were (n=5) or were not (n=7) adoptively transferred one time into neutrophil-deficient mice (diphtheria toxin-mediated, *iDTR*^f/f^*Mrp8*^Cre^) then challenged with cold. *iDTR*^f/f^ mice (n=8) are WT-equivalent negative controls. **(n)** Core body temperature and **(o)** survival were measured over 24 hr**. (p)** WT neutrophils (2.5x10^6^) were (n=3) or were not (n=4) adoptively transferred one time into neutrophil-deficient mice (*iDTR*^f/f^*Mrp8*^Cre^) then mice were transferred to metabolic cages set to 22°C to induce a mild cold challenge. *iDTR*^f/f^ mice (n=12) serve as WT-equivalent negative controls. Energy expenditure (heat) was measured over time with the light phase unshaded and the dark phase shaded. Student’s *t*-test (a, c, d, g-i, l-m), Two-way ANOVA (p) with Tukey’s (b, e), Fisher’s LSD (k), or Dunnett’s post-hoc test (n), Log-rank test (o), *p<0.05, **p<0.01, ***p<0.001, ****p<0.0001, ns=not significant.

To test whether neutrophils regulate physiological adaption to cold environmental temperatures, two distinct neutrophil depletion approaches were employed. First, we treated wildtype (WT) mice with a neutrophil-specific anti-Ly6G antibody to deplete this cell type or a non-specific isotype control antibody (IgG) and exposed them to a 5-day cold challenge. Anti-Ly6G antibody treatment led to a ∼20-fold depletion of neutrophils in BAT compared to IgG-treated controls (**Fig 2g**, **Extended Data Fig 2b**). After the cold challenge, BAT mass (**Fig 2h**), core body temperature (**Fig 2i**), and BAT surface temperature as measured by live-animal FLIR thermography (**Fig 2j-k**) were significantly lower in anti-Ly6G-treated mice compared to IgG-treated controls. Furthermore, BAT surface temperature was maintained stably in IgG-treated control mice at 24 hours and 5 days, however anti-Ly6G-treated mice had significant reduced BAT surface temperature at 24 hours, which declined further by 5 days of cold exposure (**Fig 2k**). Of note, the BAT surface temperature measured by FLIR thermography is the equilibrated temperature at the interface of their warm skin/fur and the cold ambient temperature, which yields a lower BAT surface temperature. Furthermore, histological analyses demonstrated that BAT from anti-Ly6G-treated mice had fewer lipid droplets and lower total lipid droplet area compared to IgG-treated control mice, which may suggest thermogenic dysregulation due to aberrant fuel depletion (**Fig 2l**). This finding is consistent with prior studies demonstrating that neutrophils promote lipid storage in WAT^15^. Intriguingly, BAT from anti-Ly6G-treated mice exhibited a non-significant increase in expression of the thermogenic protein Uncoupling protein 1 (UCP1, **Extended Data Fig 2c-d**). This suggests that BAT may increase UCP1-dependent thermogenesis to compensate for loss of neutrophils and that neutrophils may support cold defense via a UCP1-independent mechanism.

An advantage of antibody-mediated depletion of neutrophils is that it can be used in WT mice without the potential for genetic off-target effects, but depletion efficacy can vary. To address this limitation, we also generated iDTR^f/f^ x *Mrp8*^Cre^ mice^37^ and administered diphtheria toxin (DT) to specifically eliminate neutrophils with high efficiency (**Extended Data Fig 2e-f**). DT/iDTR-induced neutrophil depletion led to a marked reduction in BAT surface temperature after 6 hours of cold exposure (**Fig 2m**). We next established a method for selective adoptive transfer of WT neutrophils into BAT via interscapular injection to replete BAT neutrophils in the DT/iDTR-induced depletion model (**Extended Data Fig 2g-h**). We observed a rapid decline in core body temperature in neutrophil-depleted mice compared to the iDTR^f/f^ controls treated with diphtheria toxin, and this phenotype was rescued by the adoptive transfer of WT neutrophils into BAT (**Fig 2n**). Strikingly, iDTR^f/f^*Mrp8*^Cre^ mice treated with DT had significantly lower survival when challenged with cold, and this fate was also rescued by adoptive transfer of WT neutrophils into the BAT (**Fig 2o**). Next, we singly housed these 3 groups of mice in metabolic cages, a housing condition that induces a mild cold challenge due to the inability to huddle with other mice, to measure whole-body energy expenditure. Mice lacking neutrophils had significantly lower energy expenditure (heat) compared to iDTR^f/f^ controls, and mice that received adoptively transferred neutrophils exhibited a near-complete reversal of the energy expenditure defects (**Fig 2p**). This decrease in energy expenditure was not associated with changes in physical activity levels or food intake (**Extended Data Fig 2i-l**). These complementary approaches collectively demonstrate a previously unrecognized requirement of neutrophils for normal adaptive thermogenesis and defense of core body temperature in response to cold environmental temperatures.

### Neutrophils interact with mitochondria from brown adipocytes and are metabolically reprogrammed

Thermogenically stressed brown adipocytes are known to eject damaged mitochondria as a mitochondria quality control mechanism, and these extracellular mitochondria are taken up by tissue-resident macrophages for degradation and removal from the tissue^38,39^. To determine how cold exposure affects mitochondria transfer from brown adipocytes to macrophages, neutrophils, and other cell types, we generated adipocyte-specific mitochondria reporter (MitoFat) mice^18,40^ and exposed them to RT or cold. Using high-dimensional spectral flow cytometry, we found that neutrophils were the dominant acceptor cell type of brown adipocyte-derived mitochondria compared to other immune cells at RT, in agreement with our previous studies^18^, and that cold exposure was associated with a marked increase in mitochondria transfer to neutrophils (**Fig 3a-b**). Consistent with this finding, the proportion of neutrophils that were positive for adipocyte-derived mtD2 signal was significantly increased in mice exposed to the cold (**Fig 3c**) and significantly decreased in mice housed for 5 days at thermoneutrality (30 °C, **Extended Data Fig 3a**).

**Figure 3.**
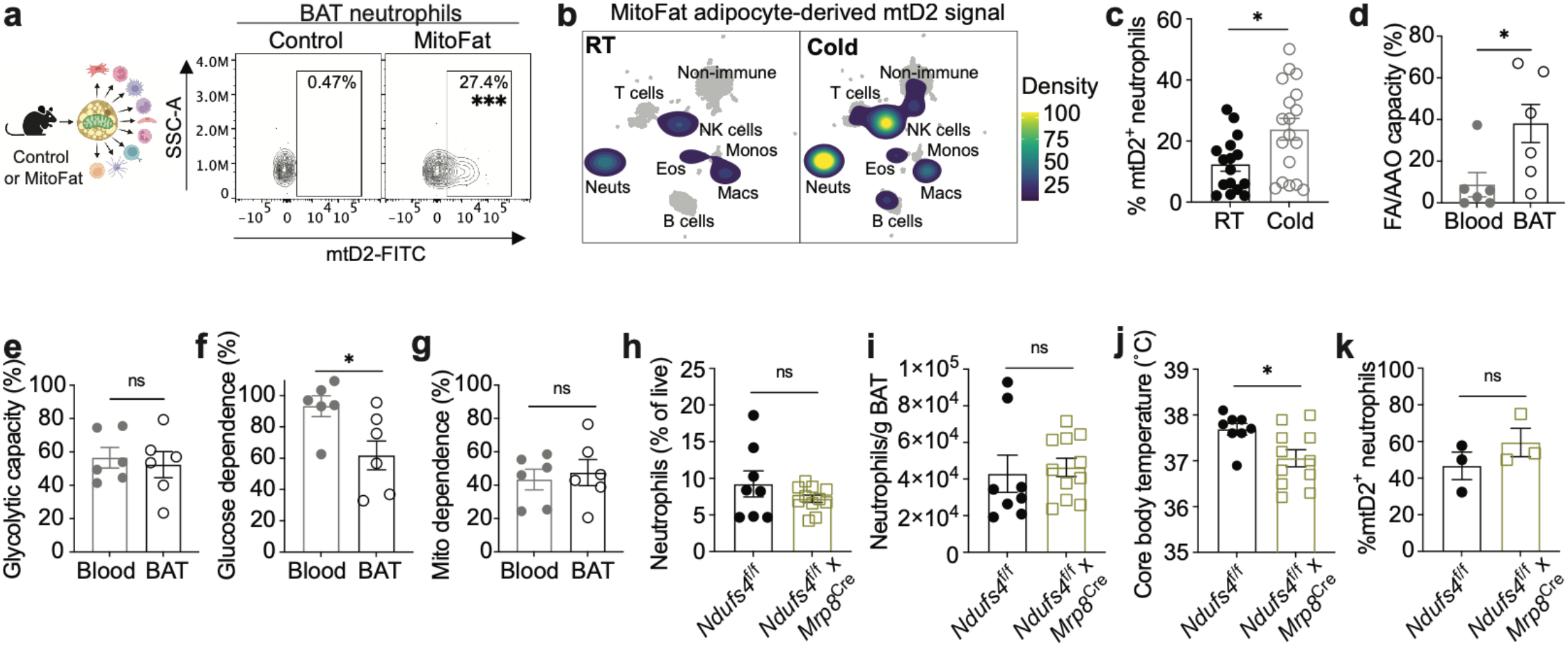
Neutrophils capture mitochondria from brown adipocytes and are metabolically reprogrammed. **(a)** Adipocyte-specific mitochondria reporter (MitoFat) mice contain green mtD2^+^ mitochondria only in mature adipocytes and can be used to track mitochondria transfer to other cells *in vivo*. **(b)** UMAP clustering of immune cells in BAT with mtD2 density overlay at RT or 24 hr after cold exposure (5°C). **(c)** Percentage of BAT neutrophils that contain adipocyte-derived mitochondria at RT (n=16) or 24 hr after cold exposure (n=18). **(d-g)** SCENITH was performed on BAT and blood neutrophils to determine relative **(d)** fatty acid/amino acid oxidation (FA/AAO) capacities, **(e)** glycolytic capacity, **(f)** glucose dependence, and **(g)** mitochondria (mito) dependence, with n=3-5 mice per biological replicate (n=6/tissue). **(h-j)** Neutrophil-specific Complex I deficient mice (*Ndufs4*^f/f^*Mrp8*^Cre^, n=11) and littermate controls (*Ndufs4*^f/f^, n=8) were challenged with cold for 24 hr. **(h)** Percent of live neutrophils in BAT, **(i)** neutrophils per gram of BAT, and **(j)** core body temperature 24 hr after cold exposure. **(k)** CD45.2^+^ *Ndufs4*^f/f^ (n=3) or *Ndufs4*^f/f^*Mrp8*^Cre^ (n=3) neutrophils were adoptively transferred into the BAT of CD45.1 global mtD2^+^ mice (in which all cells contain green mtD2^+^ mitochondria) and the percentage of CD45.2^+^ donor neutrophils that had received mitochondria was measured via flow cytometry 24 hr after adoptive transfer. Student’s *t*-test (a, c, d-k), *p<0.05, ***p<0.001, ns=not significant.

Neutrophils undergo reprogramming to facilitate their tissue-specific functions^10^, and generally rely on glycolysis for their energy production and inflammatory functions^41,42^. We hypothesized that the enhanced expression of mitochondrial metabolism enzymes in BAT neutrophils (**Fig 1j-k**) was a local metabolic adaptation to mediate their role in supporting cold defense. To test this idea, we employed the flow cytometry-based SCENITH^TM^ methodology^43^, which allows for the dual measurement of a cell’s capacity to utilize and depend upon glycolysis or mitochondrial oxidative metabolism. BAT neutrophils demonstrated increased mitochondria-linked oxidative capacity (**Fig 3d**) without altered glycolytic capacity (**Fig 3e**) compared to blood neutrophils. Furthermore, although BAT neutrophils depended less on glucose (**Fig 3f**), their dependence on mitochondrial metabolism was comparable to that of blood neutrophils (**Fig 3g)**.

To test whether oxidative phosphorylation regulates BAT neutrophil responses to the cold or defense of core body temperature, we generated *Ndufs4*^f/f^ x *Mrp8*^Cre^ mice to genetically disrupt mitochondrial Complex I activity in neutrophils and exposed these mice or *Ndufs4*^f/f^ controls to the cold. BAT neutrophil frequencies (**Fig 3h**) and numbers (**Fig 3i**) were comparable in *Ndufs4*^f/f^ and *Ndufs4*^f/f^ x *Mrp8*^Cre^ mice, indicating that NDUFS4 expression in neutrophils is not required for their accumulation in BAT. However, *Ndufs4*^f/f^ x *Mrp8*^Cre^ mice had lower core body temperatures (**Fig 3j**), indicating that neutrophil mitochondrial Complex I activity is required for optimal defense of core body temperature in the cold.

Our previous studies indicated that NDUFS4-deficient macrophages can import extracellular mitochondria and that this process can rescue cell-intrinsic defects in their aerobic respiration^18^. Therefore, we initially hypothesized that NDUFS4-deficient neutrophils might acquire more adipocyte-derived mitochondria than NDUFS4-sufficient controls as a compensatory response to rescue their genetic defect in Complex I activity. To test this, we adoptively transferred *Ndufs4*^f/f^ or *Ndufs4*^f/f^ x *Mrp8*^Cre^ neutrophils (both on a CD45.2 background) into the BAT of CD45.1 mtD2^+/-^ mitochondria reporter mice. However, we observed no difference in the frequencies of CD45.2 mtD2^+^ neutrophils between the 2 genotypes (**Fig 3k**), suggesting that NDUFS4-deficient neutrophils in BAT do not acquire more adipocyte-derived mitochondria to compensate for their cell-intrinsic metabolic defect.

We also considered the possibility that neutrophils might directly generate heat in BAT and thereby contribute to cold defense. We used the temperature-sensitive dye ERThermAC (signal intensity is inversely proportional to temperature) coupled with flow cytometric analysis and found that BAT neutrophils exhibited higher ERThermAC mean fluorescence intensity (MFI), indicative of lower cellular temperature, after 24-hour cold challenge compared to RT counterparts (**Extended Data Fig 3b**). This result suggests that neutrophils are unlikely to directly contribute to heat production, at least in the context of a cold challenge.

### Neutrophils synthesize ether lipids and release NETs to support cold defense

It has been reported that damaged mitochondria can stimulate the formation of neutrophil extracellular traps (NETs) in certain settings^44^. Furthermore, activated platelets release their mitochondria, which in turn promote NET formation by neutrophils^45^. Therefore, we hypothesized that transfer of mitochondria from brown adipocytes to neutrophils might elicit NET formation in BAT neutrophils. To investigate this, we co-stained MitoFat BAT neutrophils with ZombieNIR to exclude dead/permeabilized cells and Sytox Green to measure extracellular DNA, a component of NETs^1^. We found that mtD2^+^ BAT neutrophils exhibited higher Sytox Green MFI than mtD2^-^ BAT neutrophils (**Fig 4a**). In addition, BAT neutrophil NET formation did not depend on NDUFS4 (**Extended Data Fig 4**). However, measuring Sytox positivity on intact, live cells does not necessarily reflect NET formation in part because extracellular DNA may non-specifically adhere to cells. Therefore, we also measured myeloperoxidase (MPO)-DNA complexes in BAT as a complementary approach to measure NET formation *in vivo* and found that NETs were present in BAT at RT and were further increased during cold challenge (**Fig 4b**). To test whether neutrophils use NETs to capture mitochondria released by brown adipocytes, we adoptively transferred neutrophils from CD45.2 wildtype and CD45.2 PAD4 KO mice, which have impaired NET formation^46^, into CD45.1 mtD2^+/-^ mitochondria reporter mice BAT. We found that the frequencies of mtD2^+^ WT and mtD2^+^ PAD4 KO neutrophils were comparable 24 hours after the adoptive transfer (**Fig 4c**). These data suggest that PAD4 and NETs are dispensable for neutrophils to physically interact with adipocyte-derived mitochondria.

**Figure 4.**
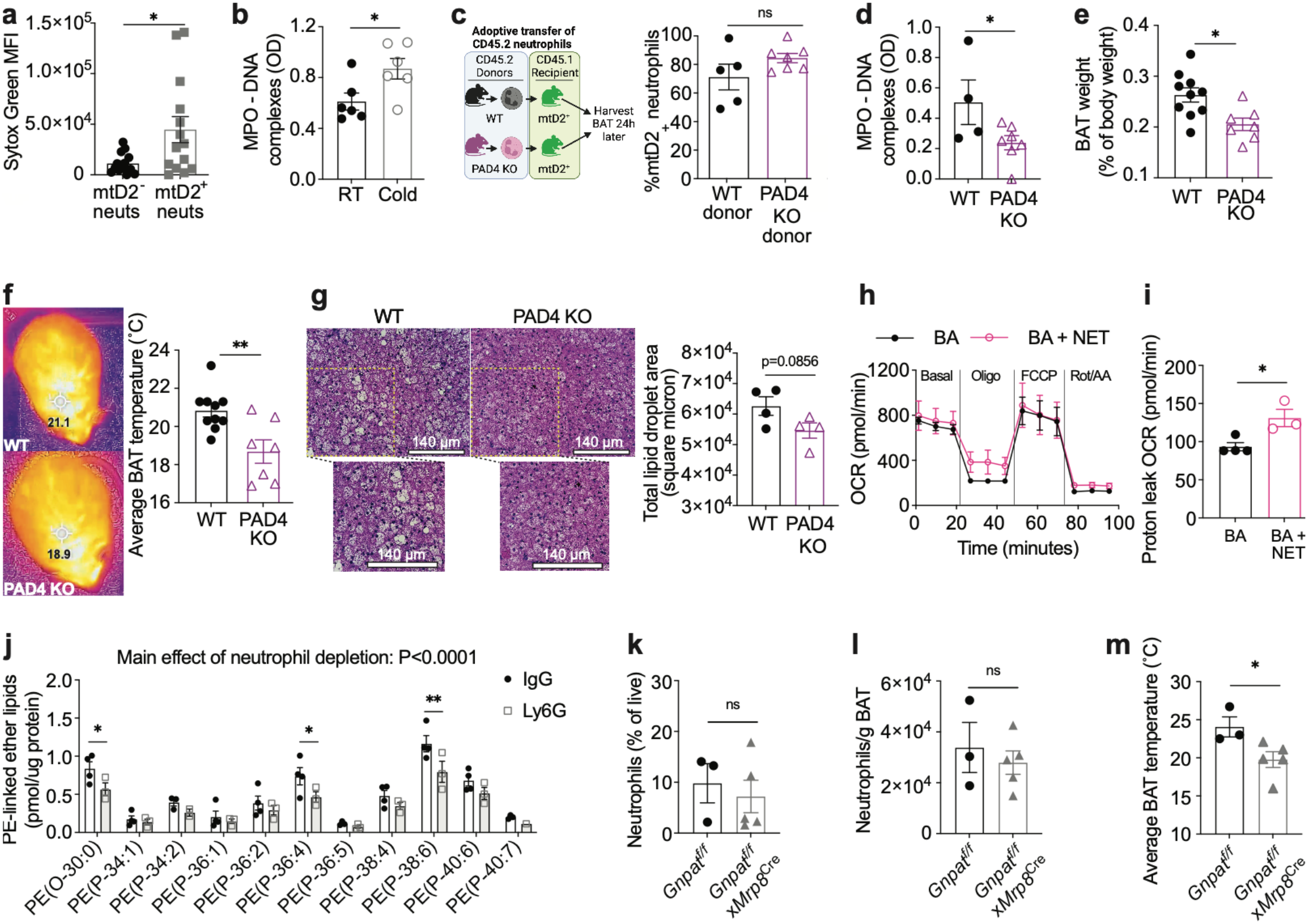
Neutrophils release NETs to support cold defense. **(a)** Neutrophils that have (mtD2^+^) or have not (mtD2^-^) captured brown adipocyte-derived mitochondria were assessed for NET production via flow cytometric measurement of extracellular Sytox Green^+^ DNA, n=14. **(b)** NET formation was assessed by measurement of MPO-DNA complexes via ELISA in BAT from WT mice housed at RT (n=6) or 24 hr after cold exposure (n=6). **(c)** CD45.2^+^ WT (n=5) or PAD4 KO (n=7) neutrophils were adoptively transferred into the BAT of CD45.1 global mtD2^+^ mice (in which all cells have green mtD2^+^ mitochondria) and housed at RT. Mitochondria transfer to WT and PAD4 KO donor neutrophils was measured via flow cytometry. **(d)** NET formation was evaluated by measurement of MPO-DNA complexes via ELISA in BAT from WT (n=4) and PAD4 KO (n=7) mice housed at RT. **(e-g)** WT (n=10) or PAD4 KO (n=7) mice were challenged with cold for 24 hr followed by **(e)** measurement of BAT weight (% of body weight), **(f)** average BAT surface temperature 24 hr after cold challenge, and **(g)** representative hematoxylin and eosin staining images of BAT 24 hr after cold challenge (scale bar=140 µm) with quantitation of total lipid droplet area in WT (n=4) and PAD4 KO (n=4) mice. **(h-i)** Brown adipocytes (BA) were cultured in the presence (n=3) or absence (n=4) of isolated NETs for 16 hr, then subjected to a Seahorse Mitochondrial Stress Test, and oxygen consumption rate (OCR) due to proton leak was calculated. **(j)** WT mice were treated with anti-Ly6G antibody to deplete neutrophils (n=6) or a non-specific IgG isotype control (n=4) the day before and each day after cold exposure for 5 days. BAT was harvested for mass spectrometric profiling of ether lipids. **(k-m)** Neutrophil-specific GNPAT deficient mice (*Gnpat*^f/f^ x *Mrp8*^Cre^, n=5) and littermate controls (*Gnpat*^f/f^, n=3) were challenged with cold. **(k)** Percent of live neutrophils in BAT, **(l)** neutrophils per gram of BAT, and **(m)** average BAT temperature 24 hr after cold exposure. Student’s *t*-test (a-g, I, k-m), two-way ANOVA with Fisher’s LSD post-hoc test (j), *p<0.05, **p<0.01, ns=not significant.

We next tested whether NETs contribute to BAT function by exposing wildtype and PAD4 KO mice to the cold. We first confirmed that PAD4 KO mice had significantly reduced MPO-DNA complexes in BAT (**Fig 4d**). Importantly, PAD4 KO mice exhibited decreased BAT mass (**Fig 4e**) and lower BAT surface temperature (**Fig 4f**) than WT controls. Histological analysis also revealed that BAT from PAD4 KO mice had significantly lower total lipid droplet area compared to wildtype mice (**Fig 4g**), recapitulating the phenotype we observed in neutrophil-deficient mice using the anti-Ly6G antibody depletion method (**Fig 2i**). A limitation of the PAD4-deficient mouse is that PAD4 has other functions outside of NET formation^47^. Therefore, we tested whether NETs isolated from bone marrow-derived neutrophils are sufficient to alter mitochondrial respiration in cultured brown adipocytes using Seahorse Mitochondrial Stress Test assays. Indeed, brown adipocytes treated with isolated NETs had higher oxygen consumption rates during the oligomycin phase of the assay (**Fig 4h**) and, correspondingly, higher levels of proton leak than control cells (**Fig 4i**). It has recently been reported that neutrophil lipid remodeling, and specifically ether lipids, regulate NET formation^48,49^. While ether lipids are scarce in most tissues and cell types, over half of the phosphatidylethanolamine pool in neutrophils are ether lipids^50–53^. Ether lipids are also important for brown adipocyte function, where they are produced in peroxisomes to support adaptive thermogenesis via promotion of mitochondrial fission^54^, so we next sought to investigate the role of neutrophil ether lipids in supporting brown fat function. To determine the contribution of neutrophils to the BAT ether lipid pool, we treated mice with anti-Ly6G to deplete neutrophils, or anti-IgG control, then challenged with cold for 5 days. We then harvested BAT for mass spectrometry profiling of ether lipids and found that neutrophil-depleted mice had significantly lower BAT ether lipid levels than their IgG-treated counterparts (**Fig 4j**). To test whether neutrophil ether lipid synthesis is required for cold defense, we generated *Gnpat*^f/f^ x *Mrp8*^Cre^ mice to genetically disrupt glyceronephosphate O-acyltransferase (GNPAT), a key peroxisomal enzyme that is required to initiate the biosynthesis of ether lipids, specifically in neutrophils^55^. Following a 24-hour cold challenge, BAT neutrophil frequencies (**Fig 4k**) and numbers (**Fig 4l**) were comparable in *Gnpat*^f/f^ and *Gnpat*^f/f^ x *Mrp8*^Cre^ mice, indicating that GNPAT expression in neutrophils is not required for their accumulation in BAT. However, *Gnpat*^f/f^ x *Mrp8*^Cre^ mice had lower average BAT temperature (**Fig 4m**) and trending lower core body temperature (**Extended Data Fig 5a**) than *Gnpat*^f/f^ mice. Collectively, these data suggest that BAT neutrophils produce ether lipids and release NETs to support optimal cold defense (**Extended Data Fig 5b**).

## Discussion

Despite being short-lived and having a purportedly limited transcriptional capacity, neutrophils are highly versatile innate immune cells that regulate multiple physiological processes including hematopoiesis^12^, sleep^11,56^, liver metabolism^13^, lung development^14^, pregnancy^57^, and others. Our studies reveal a previously unknown role for neutrophils in regulating BAT function by promoting cold defense. Brown adipocytes responding to cold stress eject damaged mitochondria, which are removed by BAT-resident macrophages to support adaptive thermogenesis^38^. Here, we find that neutrophils are recruited into BAT in response to cold stress and are essential for adaptive thermogenesis, defense of core body temperature, and preservation of lipid droplets in BAT. Neutrophils in BAT undergo transcriptional and metabolic reprogramming as they adapt to the local tissue microenvironment of this tissue, characterized in part by increased mRNA and protein expression of oxidative phosphorylation-associated genes and an increased capacity for oxidative phosphorylation, as measured by SCENITH. Interestingly, the ability of BAT neutrophils to support defense against cold temperatures is at least partially dependent on mitochondrial Complex I activity, as deletion of NDUFS4 specifically in neutrophils leads to decreased core body temperature in mice exposed to the cold.

Thermogenically stressed brown adipocytes are known to eject damaged mitochondria into the BAT interstitium^38^. Although macrophages are reported to take up and degrade these damaged mitochondria in BAT, our data indicate that neutrophils are the dominant acceptor of ejected brown adipocyte-derived mitochondria. Our data suggest that neutrophils physically interact with adipocyte-derived extracellular mitochondria, triggering the formation of NETs that contribute to BAT function. Several lines of evidence support this idea. First, PAD4-deficient mice appear to have decreased NETs in BAT (as is the case in other tissues^58–63^), have BAT neutrophils with lower extracellular DNA on their surface (one component of NETs), and exhibit impaired defense of core body temperature and loss of lipid content in brown adipocytes. Second, the impaired BAT function in PAD4 KO mice is phenocopied in mice that are depleted of neutrophils. Third, NETs isolated from neutrophils were sufficient to induce proton leak in cultured brown adipocytes.

While NETs have largely been reported to potentiate inflammation, damage tissues and exacerbate a wide array of pathological conditions^64,65^, our data suggest a homeostatic role for NETs in BAT. Given the proteobacterial origins of mitochondria^66^ and the role of NETs in pathogen defense, we speculate that neutrophils sense extracellular mitochondria released from stressed adipocytes to trigger this ancient antimicrobial response to defend against hypothermia. It remains unclear how neutrophils migrate into BAT in response to cold environmental temperatures. While it is possible that brown adipocytes release chemotactic signals to recruit neutrophils, as was shown to be the case for neutrophils in WAT^15^, these innate immune cells are also known to migrate to warmer temperatures in a process called “thermotaxis”^67,68^. As such, it is possible that neutrophils sense local BAT temperature and receive information from brown adipocytes via mitochondria transfer to identify their anatomic location and/or fine-tune their support of BAT function. It is possible that brown adipocyte-derived mitochondria elicit signaling pathways that drive a BAT-specific neutrophil phenotype, though this speculative hypothesis remains to be determined.

Our studies raise many unanswered questions. It remains to be determined how neutrophils regulate brown adipocyte function mechanistically. One possibility is that neutrophils may regulate lipolysis and lipid oxidation in brown adipocytes, as was shown in white adipocytes^15^. As our data demonstrate that neutrophil ether lipid synthesis is required for optimal BAT function, it is also possible that neutrophils utilize NETs to deliver ether lipids or other key metabolites or factors to support thermogenesis. A recent study demonstrated that branched-chain fatty acids contribute to a UCP1-independent mechanism of promoting brown fat thermogenesis via peroxisomal oxidation^69^. As our data demonstrate that neutrophils support brown fat activation independently of UCP1, future studies are needed to determine how neutrophil ether lipid delivery and branched-chain fatty acid oxidation may be working in tandem to support brown fat function. Further studies are also needed to determine the potential functional roles and mechanisms of BAT neutrophil responses in other forms of physiologic adaptation to nutrient stress (e.g., fasting and exercise) or in diseases characterized by BAT dysfunction (e.g. obesity, type 2 diabetes, and aging). Indeed, aging is associated with both whitening of BAT and neutrophil accumulation in BAT^17^, suggesting that that neutrophils might be recruited into the BAT in this context to compensate for aging-associated declines in BAT function.

In the 1950s, it was reported that dogs and humans experiencing hypothermia exhibit low neutrophil counts in peripheral blood^5,6^. Our studies 70 years later show that a similar response occurs in the blood of mice in association with accumulation of neutrophils in BAT, where these innate immune cells undergo transcriptional and metabolic reprogramming to support adaptive thermogenesis and defense of core body temperature.

## Acknowledgements

Funding for this study was provided to JRB by the National Institutes of Diabetes and Digestive and Kidney Diseases (R01 DK140330 and P30 DK056341), National Institute of Neurological Disorders and Stroke award (1R01NS134932R01NS), and Burroughs Wellcome Fund (CAMS #1019648). SJK received support from the W.M. Keck Foundation Postdoctoral Fellowship in Molecular Medicine and the NIH/NIDDK T32 Institutional National Research Service Award (NRSA) (T32 DK007120) at Washington University in St. Louis. WJ is supported by American Heart Association (AHA) Postdoctoral Fellowship 24POST1244220. RG is supported by AHA Predoctoral Fellowship 24PRE1189775. SRC is supported by NSF 2152221. JMW received support from the NIH T32 AI007163 and National Institutes of Allergy and Infectious Disease (F31AI18383). MB is supported by the DRC at Washington University in Saint Louis (P30 DK020579). CLS is funded by the Burroughs Wellcome Fund (PATH #1016714) and NIH (R01 AI17902). KM is funded by start-up funds from the Department of Medicine, University of Rochester School of Medicine & Dentistry. Additional funding for this work was supported by grants from the NIH (R01HL160808 and R01HL163019 to RAC), and the American Heart Association (24SCEFIA1262494 to FD and 25EIA1417353 to RAC). IJL was supported by the NIH grant R01DK133344. The study was supported by the Musculoskeletal Research Center histology core facility (P30 AR074992) and the Metabolic Tissues Function core facility, supported by the NIH/NIDDK Diabetes Research Center (P30 DK020579) at Washington University in St. Louis. RNA sequencing was performed by the Genome Technology Access Center at the McDonnell Genome Institute (GTAC@MGI) at Washington University School of Medicine, supported by the Institute of Clinical and Translational Sciences/NCATS CTSA award UL1 TR002345, and Siteman Cancer Center/NCI CCSG grant P30 CA091842. The *Ndufs4^f/f^* mice were a generous gift from Dr. Philip Morgan (Seattle Children’s Hospital).

## Author contributions

SJK performed experiments, analyzed data, interpreted results, and wrote the manuscript. JSB, FD, RLF, WJ, DL, RG, SV, SRC, JMW, JRM, and RW performed experiments, analyzed data, and interpreted results. FD, NB, RAC, KM, MB, IJL and CLS gave scientific guidance, provided essential reagents and interpreted results. JRB conceived of the project, secured funding, performed experiments, interpreted results, and wrote the manuscript. All authors contributed to writing, editing, and/or revising this manuscript and approved the final version.

## Data Availability Statement

All data supporting the findings of this study are available within the paper and its Supplementary Materials or are available by request to the corresponding author.

## METHODS

### Mice

Wildtype C57BL6/J mice were either purchased from The Jackson Laboratory (strain #000664) or bred in-house for all experiments. Padi4 (JAX strain #030315) and *Mrp8*^Cre^ (JAX strain # 021614) mice were a generous gift from Dr. Christina Stallings (Wash U). The *Ndufs4^f/f^* mice were a generous gift from Dr. Philip Morgan (Seattle Children’s Hospital). *Gnpat*^f/f^ mice on a C57BL/6J background were generated in the laboratory of Irfan J. Lodhi (WashU) using CRISPR/Cas9-mediated genome editing. CRISPR genome editing was performed by the Genome Engineering and iPSC Center at Washington University. Guide RNAs targeting introns 4 and 12 were used together with Cas9 and single-stranded oligodeoxynucleotide (ssODN) donor templates to insert LoxP sites flanking exons 5–12 by homology-directed repair. Correctly targeted founders were identified by PCR and confirmed by sequencing. *Gnpat*^f/f^ mice were subsequently crossed with *Mrp8*^Cre^ mice to generate neutrophil-specific *Gnpat* knockout mice. ROSAiDTR^f/f^ were a generous gift from Dr. Derick Okwan-Duodu (Stanford, JAX strain #008040). Adipocyte-specific mitochondria reporter (MitoFat) mice were generated as previously described^40^. Briefly, mtDendra2Flox/Flox (PhAM Flox; referred to as mtD2^f/f^; JAX strain #18385) were bred to *Adipoq*^Cre/+^ mice (JAX strain #28020) to generate MitoFat mice (mtD2^f/+^*Adipoq*^Cre+/−^) or Cre-negative controls (mtD2^f/+^). mtD2^f/f^ mice were bred to CD45.1 mice to generate CD45.1 mtD2 mice. mtD2^f/f^ mice express mtD2 under control of a ROSA26 Flox-STOP-Flox system, enabling specific expression of mtD2 in cells that express Cre recombinase^70^. All mice had *ad libitum access* to Normal Chow Diet and water and were housed in a specific-pathogen-free facility with a 12h:12h light:dark cycle (lights on from 0600 to 1800). Experiments were performed in both male and female mice aged between 7 and 14 weeks. Animals were randomly assigned to n=2– 5 mice per group per experiment, unless otherwise indicated, and data represent at least 2 independent experiments that were pooled for analysis. Mice were euthanized using isoflurane immediately prior to harvesting any tissues mentioned. All experiments adhered to the guidelines of the Institutional Animal Care and Use Committee (IACUC) at Washington University in St. Louis and were performed under IACUC-approved protocol (25-0241).

### Isolation of stromal vascular fraction from adipose tissues

The stromal vascular fraction (SVF) from mouse adipose tissues was isolated as previously described^18^. Briefly, gWAT, iWAT, and BAT were harvested then finely minced and digested in 4 mL high glucose DMEM (Gibco) containing 1 mg/mL collagenase type II (Sigma-Aldrich, cat# C6885). Samples were incubated at 37°C for 1 hr in an orbital shaker rotating at 140 rpm while tilted at a 90° angle. Single-cell suspensions were filtered through a 100 µm nylon mesh filter then washed twice with 5 mL of Wash Media (high glucose DMEM with 5% FBS, 2 mM L-glutamine, and 100 U/mL penicillin-streptomycin). Cells were pelleted by centrifugation at 500 *× g* at 4°C for 5 mins. Floating adipocytes and the supernatant were aspirated, and the SVF pellet was resuspended in 1 mL Red Blood Cell ACK Lysis Buffer (Gibco) and incubated at room temperature for 3 mins. Red blood cell lysis was quenched with 10 mL Wash Media and the SVF was pelleted by centrifugation at 500 *x g* at 4°C for 5 mins. The pellet was resuspended in Wash Media for subsequent flow cytometry staining or primary adipocyte differentiation experiments.

### Isolation of blood immune cells

Blood (20 µL) was collected retro-orbitally into 1 mL Red Blood Cell ACK Lysis Buffer (Gibco) and incubated on ice for 5 mins. Red blood cell lysis was quenched with 10 mL Wash Media and the cells were pelleted by centrifugation at 500 *x g* at 4°C for 5 mins. The pellet was resuspended in Wash Media for subsequent flow cytometry staining or cell sorting experiments.

### High-dimensional spectral flow cytometry

SVF cells were plated into 96-well round-bottom plates in Wash Media, washed with 200 μL DPBS, then resuspended in 50 μL Zombie Near Infrared (Zombie-NIR; 1:1,000; BioLegend) in DPBS. After incubating in the dark on ice for 5 mins, the Zombie-NIR dye was quenched with 150 μL FACS Buffer (DPBS with 2.5% heat-inactivated FBS and 2.5 mM EDTA). Cells were pelleted at 500 x *g* at 4°C for 3 mins then resuspended in 30 μL of 5 mg/mL FcBlock (rat anti-mouse CD16/32, clone 2.4G2, BD Biosciences) diluted in Brilliant Stain Buffer (BD Biosciences) and incubated on ice for 15 mins. Antibody cocktail (2X) was made in Brilliant Stain Buffer and 30 µL of the cocktail was added to each well. The 2X antibody cocktail included the following antibodies (final dilutions are all 1:300 unless otherwise indicated): SiglecF-BV421 (1:400, clone E50-2440, BD Horizon, cat# 562681), CD11b-Pacific Blue (clone M1/70, BioLegend, cat# 101224), IL33Rα-Biotin (clone DIH9, BioLegend, cat# 145308), Ly6C-BV570 (1:400, clone HK1.4, BioLegend, cat# 128030), F4/80-BV650 (clone BM8, BioLegend, cat# 123149), Ly6G-BV711 (clone 1A8, BioLegend, cat# 127643), B220-BV750 (clone RA3-6B2, BioLegend, cat# 103261), TCRβ-Alexa Fluor 488 (clone H57-597, BioLegend, cat# 109215), CD8a-Spark Blue 550 (clone 53-6.7, BioLegend, cat# 100780), CD45-PerCP (1:200, clone 30-F11, BioLegend, cat# 103130), TCRγδ-PE (clone GL3, BioLegend, cat# 118108), CD64-PE/Dazzle594 (clone X54-5/7.1, BioLegend, cat# 139320), CD4-PE/Fire 640 (clone GK1.5, BioLegend, cat# 100482), CD62L-PE/Cy5 (clone MEL-14, BioLegend, cat# 104410), CD11c-PE/Cy5.5 (clone N418, cat# 35-0114-82, Invitrogen/eBioscience), CXCR2-PE/Cy7 (1:200, clone SA044G4, BioLegend, cat# 149315) or PE/Cy7-CD45.2 (1:200, clone 104, BioLegend, cat# 109830), MHC-II-PE/Fire 810 (clone M5/114.15.2, BioLegend, cat# 107667), CD45.1-APC (1:200, BioLegend cat# 110714), CD19-Spark NIR 685 (clone 6D5, BioLegend, cat# 115568), CD9-APC/Fire 750 (clone MZ3, BioLegend, cat# 124814), and NK1.1-APC/Fire 810 (clone S17016D, BioLegend cat# 156520) in Brilliant Stain Buffer supplemented with 5 µg/mL FcBlock. In noted experiments, the 2X antibody cocktail included 100 nM Sytox Green (Thermo Fisher Scientific cat# S7020). Cells were stained in the dark, on ice, for 30 mins followed by 2 washes in 200 μL FACS Buffer. Cells were then stained with 50 μL Streptavidin-BV480 (1:300, BioLegend) in FACS Buffer for 20 mins on ice, in the dark. After 2 washes in 200 μL FACS Buffer, the cells were resuspended in 200 μL FACS Buffer and analyzed on a Cytek Aurora spectral flow cytometer configured with 4 lasers (violet, blue, yellow/ green, and red lasers), with 100 μL acquired for cell count enumeration.

### Bone marrow neutrophil isolation

Bone marrow was flushed out of the femur and tibia of mice with 10 mL HBSS^-/-^ (without Ca^2+^, Mg^2+^ supplemented with 20 mM HEPES (Corning) and 0.5% HI-FBS (Gibco). Cells were pelleted at 530 *x g* for 5 mins at room temperature and the supernatant was discarded. Red blood cells were lysed with 5 mL hypertonic 0.2% saline solutions and lysis was stopped with 5 mL of 1.6% saline solution. The cell suspension was filtered through a fresh 100 µm nylon mesh cell strainer and pelleted again at 530 *x g* for 5 mins at room temperature. The cell pellet was resuspended in 6 mL HBSS^-/-^, carefully layered on top of 6 mL 62% (v/v) Percoll (GE Healthcare, cat# 17-0891-01) supplemented with 20 mM HEPES (Corning), and 0.5% HI-FBS (Gibco), and centrifuged at 1,300 *x g* for 30 mins at room temperature (without braking). The purified neutrophils were collected from the bottom of the tube and washed with 10 mL HBSS^-/-^.

### Interscapular transfer

Bone marrow neutrophils (2.5x10^6^) were adoptively transferred into the interscapular space and mice were immediately moved to the cold room (5°C) or metabolic cages and core body temperature and survival were monitored. At indicated time points, animals were euthanized, and BAT SVF was isolated. Cells were then stained by standard flow cytometric approaches.

### Neutrophil depletion

For antibody-mediated depletion, anti-Ly6G (clone 1A8, Leinco Technologies, cat# L305) and corresponding isotype control (anti-rat IgG, Leinco Technologies, cat# R1367) were injected intraperitoneally at a dose of 0.2 mg. Depletion was confirmed by staining with Pacific Blue anti-Gr1 (clone RB6-8C5, BioLegend cat# 108430) and flow cytometry. For diphtheria toxin-mediated depletion, iDTR^f/f^*Mrp8*^Cre^ mice and littermate controls (iDTR^f/f^) were administered intraperitoneally with 500 ng diphtheria toxin (DT, Sigma-Aldrich, cat# D0564) in 200 µl PBS. For both methods of neutrophil depletion, mice were injected the day before cold exposure, the day of cold exposure and then every other day until termination of the experiment.

### Cell sorting

Blood and BAT neutrophils (defined as live, Ly6G^+^, CD11b^+^) were sorted on a BD Aria, directly into RPMI (Gibco) for subsequent Hema-3 staining and imaging. For bulk RNA sequencing, cells were sorted directly into RLT Buffer and then immediately placed on dry ice and stored at −80°C until RNA extraction using the RNeasy Micro Kit (Qiagen).

### RNA sequencing and analysis

ds-cDNA was prepared using the SMARTer Ultra Low RNA kit for Illumina Sequencing (Takara-Clontech) according to manufacturer’s instructions. cDNA was fragmented, blunt ended, had an A base added to the 3’ ends, and Illumina sequencing adapters were ligated to the ends. Fragments were amplified using primers incorporating unique dual index tags for 12-15 cycles and sequenced on an Illumina NovaSeq-6000 using paired end reads extending 150 bases. Basecalls and demultiplexing were performed with bcl2fastq (Illumina). A custom python demultiplexing program with one mismatch allowed in the indexing read. Reads were aligned to Ensembl release 101 primary assembly with STAR (v2.7.9a48)^71^ and gene counts were derived from the number of uniquely aligned unambiguous reads by Subread:featureCount (v2.0.349)^72^. Gene counts were adjusted for differences in library size by calculating TMM normalization size factors followed by normalizing to counts per million/CPM using the EdgeR package^73^ (R/Bioconductor). Genes not expressed in at least three samples (expression >1 CPM) and ribosomal genes were excluded. All gene counts were transformed to moderated log2CPM using voomWithQualityWeights (Limma, R/Bioconductor)^74^. For differential expression analysis, average log2 fold-changes/log2FC and p-values were computed for each gene in treated versus control samples using Limma^75^. Results were filtered for genes with Benjamini-Hochberg false-discovery rate-adjusted p-values ≤0.05 and differentially expressed genes were visualized using volcano plots. Enriched KEGG pathways were identified using the package GAGE^76^ (R/Bioconductor) to test for changes in log2FC in each term versus the log2FC of all genes outside the term. All perturbed KEGG pathways with log2FC of within-term genes significantly perturbed in a single direction versus background or in any direction compared to other genes within a given term with p-values ≤0.05 were gene as KEGG graphs using Pathview^77^ (R/Bioconductor). Principal component analysis was used to analyze gene expression patterns at the sample level.

### Histological analyses

Freshly dissected BAT was immediately immersed in 4% paraformaldehyde (PFA) in PBS (cat# sc-281692, Santa Cruz Biotechnology, Dallas, TX) and stored protected from the light at 4°C for at least 3 days. Fixed tissues were then transferred into 75% ethanol and submitted to the WashU Musculoskeletal Research Center Morphology Core for paraffin embedding, sectioning, and hematoxylin and eosin (H&E) staining. Images were captured on an Echo Rebel brightfield microscope (Discover ECHO) with a 40X Apochromat N.A. 0.95 objective configured with a 10X flip-out Achromat condenser. Images were converted to 8-bit binary, histogram normalized at 1% saturation level, then a global threshold was applied across all images, and total lipid droplet area was quantified as pixels exceeding the threshold.

### Hema-3 staining and imaging

Neutrophils were attached to coverslips by cytocentrifugation (500 *x g* for 5 mins), stained using Hema-3 Stat Pack reagents (Thermo Fisher Scientific), and images were captured with a 40X objective using a Leica DMi1 with a FLEXACAM C1 (Leica Microsystems).

### Measurement of core body temperature and BAT temperature

A rectal thermometer was used to measure core body temperature at indicated timepoints. BAT surface temperature was measured via infrared thermal imaging using the FLIR ONE Pro (Teledyne FLIR, p/n 435-0006-01). Videos of each unrestrained mouse were recorded in the cold room at indicated timepoints during cold challenge and an average BAT temperature was calculated based on at least 3 separate measurements of 3 independent parts of the BAT.

### Metabolic cage analyses

Metabolic cage analyses were performed using a 16-metabolic cage Comprehensive Laboratory Animal Monitoring System (CLAMS) (Columbus Instruments, Columbus, OH) as previously described^40^. Briefly, mice were weighed and body composition was measured using an EchoMRI 2n1 with a horizontal configuration. The mice were placed in the CLAMS cages (one mouse per cage) with a 12h:12h light-dark cycle and were provided *ad libitum* access to food and water, both of which were hung on a load cell. Mice were arranged in a staggered manner in CLAMS to ensure horizontally and vertically equal distribution of groups. Cumulative food and water intake, spontaneous activity, oxygen (O2) consumption and carbon dioxide (CO2) production were monitored. The respiratory exchange ratio (RER) was calculated by dividing the volume of CO2 produced by the volume of O2 consumed. Energy expenditure was computed using the standard equation and normalized to body weight.

### ELISA measurement of MPO-DNA complexes

Frozen BAT samples were resuspended in 200 µL RIPA buffer (Cell Signaling) supplemented with 0.25% Halt™ Protease and Phosphatase Inhibitor Single-Use Cocktail (Thermo Fisher Scientific) and homogenized using a bead mill homogenizer (Thermo Fisher Scientific). Samples were incubated for 20 mins on ice then centrifuged 15,000 *x g* for 30 mins at 4°C. The supernatants were collected, and an in-house ELISA assay was used to quantitate MPO-DNA complexes, as previously described^63^. Briefly, after overnight coating with anti-MPO antibody (2 μg/mL; Thermo Fisher Scientific, cat# PA5-16672) at 4°C, a 96-well plate was blocked with 2.5% BSA in PBS at room temperature for 2 hrs. The plate was subsequently washed before incubation with 20% human or mouse plasma in blocking buffer for 90 mins at room temperature. The plate was washed 5 times then incubated for 90 mins at room temperature with anti-DNA antibody (1:10; Cell Death Detection ELISA, 11544675001, Sigma-Aldrich). After 5 washes, the plate was developed with TMB substrate (Thermo Fisher Scientific, cat# N301). The reaction was then stopped with sulfuric acid and sample absorbances were measured at 450 nm on a Flex Station 3 (Molecular Devices).

### MetFlow

BAT SVF and blood immune cells were collected and pooled from 3-5 mice per sample. Each sample was resuspended in 400 µL Wash Media and 200 µL of the resuspensions were transferred to 2 wells of a 96-well round-bottom plate. Cells were washed in 200 µL cold PBS, centrifuged 500 *x g* at 4°C for 3 mins and stained with Zombie NIR viability dye, Fcblock, then conjugated antibodies against surface markers, as described above. After washing with FACS buffer, cells were fixed and permeabilized with the FOXP3/Transcription Factor Staining Buffer Set (Thermo Fisher eBioscience™, cat# 00-5523-00), according to the manufacturer’s protocol. Samples were stained (final antibody dilutions are all 1:200) with the following antibodies: mouse anti-ATP5A-FITC (clone 15H4C4, Abcam, cat# ab119688), rabbit anti-mouse IDH2-PE (clone EPR7577, Abcam, cat# ab212122), mouse anti-SDHA-Alexa Fluor 488 (clone 2E3GC12FB2AE2). Cells were stained for 30 mins, in the dark, on ice followed by one wash in 200 µL Perm Buffer (from the FOXP3/Transcription Factor Staining Buffer Set) and one wash in 200 μL FACS Buffer. The cells were resuspended in 200 μL FACS Buffer and analyzed on a Cytek Aurora spectral flow cytometer configured with 4 lasers (violet, blue, yellow/ green, and red lasers), with 100 μL acquired for cell count enumeration.

### SCENITH^TM^

BAT SVF and blood immune cells were collected and pooled from 3-5 mice per sample. Each sample was resuspended in 1 mL Wash Media and 200 µL of the resuspensions were transferred to 5 wells of a 96-well round-bottom plate. The plate was incubated at 37°C with 5% CO_2_ for 1 hr. A single well from each sample was then treated with 10 µL of one of the following: 1% DMSO (Sigma Aldrich), 2-Deoxy-D-Glucose (2-DG, final concentration 100 mM), Oligomycin (Oligo, final concentration 1 μM), or a combination of 2-DG and Oligo at the same final concentrations. The plate was incubated at 37°C with 5% CO_2_ for 15 mins. All wells were treated with 10.5 µL puromycin (final concentration 10 µg/mL) and the plate was incubated at 37°C with 5% CO_2_ for 40 mins. Cells were washed in 200 µL cold PBS, centrifuged 500 *x g* at 4°C for 3 mins and stained with Zombie NIR viability dye, Fcblock, then conjugated antibodies against surface markers, as described above. After washing with 200 µL FACS buffer, cells were fixed and permeabilized with the CytoFix/CytoPerm kit (BD Bioscience cat#554714), according to the manufacturer’s protocol. Intracellular staining of puromycin was done using anti-puromycin (clone 12D10, Sigma-Aldrich, cat# MABE343-AF488) and samples were incubated for 1 hr in the dark, on ice, in the fridge. Samples were washed with 200 µL PermWash buffer (from the CytoFix/CytoPerm kit), resuspended in 200 µL FACS buffer, and analyzed on a Cytek Aurora spectral flow cytometer configured with 4 lasers (violet, blue, yellow/ green, and red lasers), with 100 μL acquired for cell count enumeration.

### Primary adipocyte differentiation and culture

BAT SVF was resuspended in preadipocyte culture media (DMEM/F12 (1:1) supplemented with 10% heat-inactivated FBS, 2 mM L-glutamine, and 100 U/mL penicillin-streptomycin) and cultured in a humidified incubator at 37°C with 5% CO_2_. The next day, fresh, pre-warmed preadipocyte culture media was supplemented, and the cells were incubated at 37°C with 5% CO_2_ until reaching 100% confluency. Two days after reaching 100% confluency, the culture media was replaced with fresh, pre-warmed induction media (DMEM/F12 (1:1) supplemented with 10% heat-inactivated FBS, 2 mM L-glutamine, and 100 U/mL penicillin-streptomycin, 500 µM 3-isobutyl-1-methylxanthine (IBMX), 5 µM dexamethasone, 0.02 µM insulin, 1 nM triiodothyronine (T3), 125 µM indomethacin, and 1 µM rosiglitazone; Sigma-Aldrich) to induce adipogenesis (day 0). On day 3, the media was replaced with fresh, pre-warmed Maintenance Media (DMEM/F12 (1:1) supplemented with 10% heat-inactivated FBS, 2 mM L-glutamine, and 100 U/mL penicillin-streptomycin, 0.02 µM insulin, and 1 nM T3). Differentiation was assessed by detection of lipid accumulation. For harvest, cells were lifted with Trypsin-EDTA (0.25%, with phenol red; Cytvia) at room temperature for 2 mins.

### Seahorse

Preadipocytes from BAT SVF were isolated, seeded 5x10^4^ per well into a 24-well Seahorse plate (Agilent) and differentiated into brown adipocytes as previously reported^78^. For brown adipocyte co-culture with NETs, NETs were isolated from bone marrow-derived neutrophils. Bone marrow-derived neutrophils (5x10^6^/well) were plated in tissue culture-treated 6-well plates coated with 50 µg/mL poly-D-lysine (Gibco). Cells were stimulated with 50 nM phorbol 12-myristate 13-acetate (Sigma-Aldrich) at 37°C in 5% CO_2_ for 3 hrs to induce NETs. The plate was then centrifuged 500 *x g* for 5 mins and the supernatant was transferred into a 1.5 mL microcentrifuge tube. These tubes were centrifuged for 15 mins at 18,000 *x g* to pellet NETs. NETs were resuspended in fresh, pre-warmed Maintenance Media. NETs isolated from 5x10^6^ neutrophils were added to each well of brown adipocytes and the plate was incubated at 37°C in 5% CO_2_ overnight. The next morning, NETs were washed off and the media was replaced with pre-warmed Seahorse XF DMEM (Agilent) supplemented with 5 mM HEPES, 25 mM glucose, 31 mM NaCl, 2 mM L-glutamine and 2% w/v fatty acid-free BSA (Roche). Cells were incubated at 37°C in 0% CO_2_ for 1 hr prior to performing a Seahorse Mitochondria Stress Test (Agilent), as previously described^79^, at the Metabolic Tissues Function Core at Washington University in St. Louis. Proton leak was calculated from the OCR following manufacturer instructions.

### Mass spectrometric ether lipid profiling

Lipids were extracted using the method of Bligh and Dyer^80,81^. The organic phase was dried under a stream of nitrogen and reconstituted in methanol containing 0.5% ammonium hydroxide. Lipid species were analyzed by direct infusion electrospray ionization mass spectrometry (ESI-MS) using a Thermo Fisher LTQ Orbitrap Velos operated in both positive- and negative-ion modes. Full-scan spectra were acquired over an m/z range of 500–1000 at a resolving power of 100,000 (at m/z 400). Data acquisition and analysis were performed using Xcalibur software (Thermo Fisher Scientific). Phosphatidylethanolamine (PE) species were quantified relative to spiked internal standard, PE (14:0/14:0) (Avanti Polar Lipids), and normalized to the internal standard signal.

### Statistical analysis

In all panels, data are reported as mean ± standard error of the mean with a pool from at least 2 independent experiments. Unless otherwise specified, statistical analyses were performed in Prism v10 or v11 (Graphpad, La Jolla, CA). For two-group comparisons, paired or unpaired Student’s *t*-tests were used, with Welch’s correction applied when the standard deviations between groups differed. For three-or-more group comparisons, one-way analysis of variance (ANOVA) with Tukey or Fisher’s LSD post-hoc testing was used. For 2 x 2 or 2 x n designs, including experimental designs that involve repeated measures, two-way ANOVA with Sidak or Fisher’s LSD post-hoc testing was used. Simple linear regressions were used to determine goodness of fit and statistically significant slopes. Survival curves comparison was performed using the Mantel-Cox log-rank test. High-dimensional spectral flow cytometry data were acquired using SpectroFlo v2.0 (Cytek) and analyzed on FlowJo v10.8.1 (BD) and SpectroFlow v2.0. Cell populations were sorted to >95% purity using BD FACSAria II (BD Biosciences). Statistical significance was set to p<0.05.

