## Supplemental figures for "Neutrophils support brown adipose tissue function in the cold"

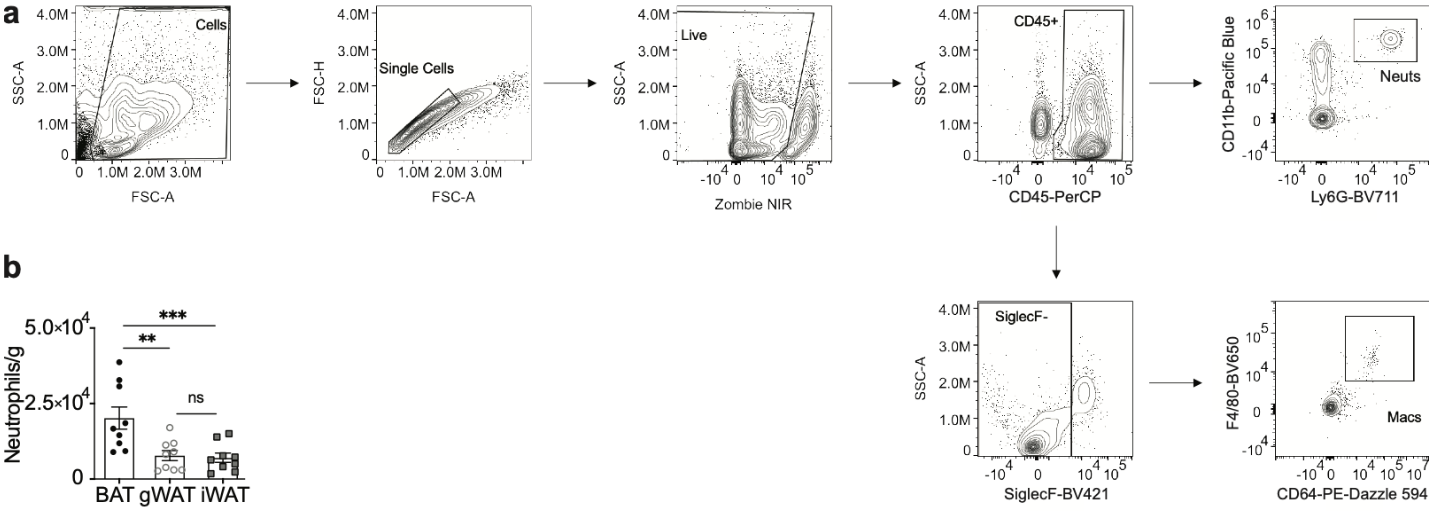


**Extended Data Figure 1. (a)** Gating strategy for neutrophils and macrophages. **(b)** Flow cytometric measurement of $CD45^+Ly6G^+CD11b^+$ neutrophils in BAT, gWAT and iWAT, n=9. One-way ANOVA with Tukey’s post-hoc test (b). **$p<0.01$, ***$p<0.001$, data accompany Figure 1.

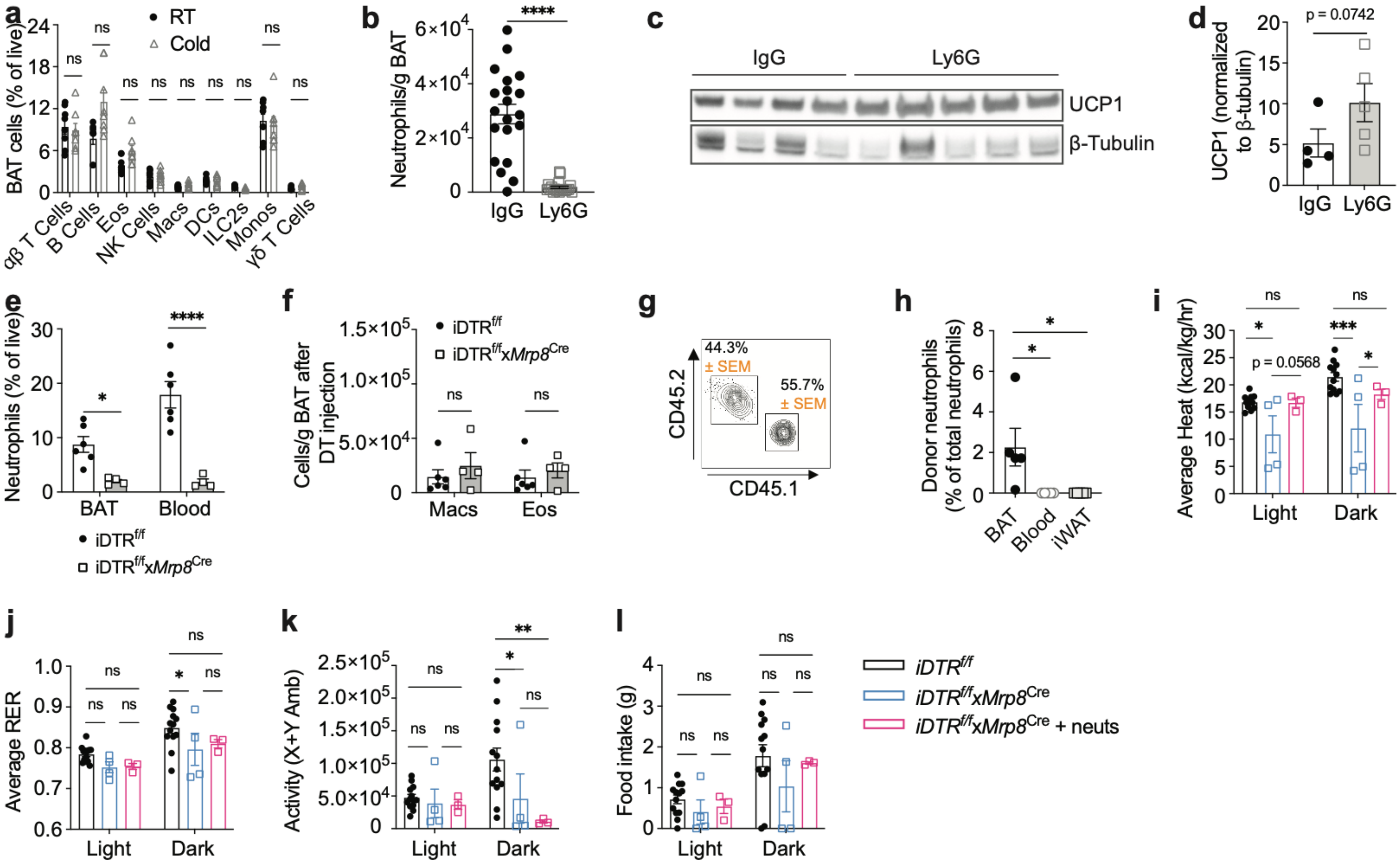


**Extended Data Figure 2. (a)** Percentage of live cells in BAT at RT (n=8) and after 24 hr cold exposure (n=8). **(b-d)** WT mice were treated with anti-Ly6G antibody to deplete neutrophils or a non-specific IgG isotype control the day before and each day after cold exposure for 5 days. **(b)** Neutrophils per gram of BAT following treatment with anti-IgG (n=20) or anti-Ly6G (n=20). **(c)** Representative Western blot images and **(d)** densitometric quantification of UCP1 protein levels in BAT of mice treated with anti-IgG (n=4) or anti-Ly6G (n=5). Densitometric analyses are normalized to β-tubulin. **(e-f)** Diphtheria toxin (DT) was administered to $iDTR^{f/f}$ (n=6) and $iDTR^{f/f}Mrp8^{Cre}$ (n=4) mice and neutrophil depletion efficiency and specificity were confirmed. **(e)** Percentage of live neutrophils in BAT and blood 24 hr after DT injection. **(f)** Number of macrophages (macs) and eosinophils (eos) per gram of BAT 24 hr after DT injection. **(g-h)** $CD45.1^+$ neutrophils ($2.5x10^6$) were injected into the interscapular space of $CD45.2^+$ wildtype mice. **(g)** The percentages of host ($CD45.2^+$) and donor ($CD45.1^+$) neutrophils in BAT were measured via flow cytometry 2 hr after adoptive transfer. **(h)** Donor ($CD45.1^+$) neutrophils were measured in BAT, blood and iWAT as a percentage of total neutrophils in each tissue via flow cytometry 24 hr after adoptive transfer, n=5. **(i-l)** WT neutrophils ($2.5x10^6$) were (n=3) or were not (n=4) adoptively transferred one time into neutrophil-deficient mice ($iDTR^{f/f}Mrp8^{Cre}$) then mice were transferred to metabolic cages set to 22˚C to induce a mild cold challenge. $iDTR^{f/f}$ mice (n=12) serve as WT-equivalent negative controls. **(i)** Average energy expenditure (heat), **(j)** average respiratory exchange ratio (RER), **(k)** ambulatory activity, and **(l)** food intake were measured during the light and dark phases. Two-way ANOVA with Bonferroni’s (a, e-f) or Fisher’s LSD post-hoc test (i-l), One-way ANOVA with Dunnett’s post-hoc test (h), Student’s *t*-test (b, d). *p<0.05, **p<0.01, ***p<0.001, ****p<0.0001. ns=not significant, data accompany Figure 2.

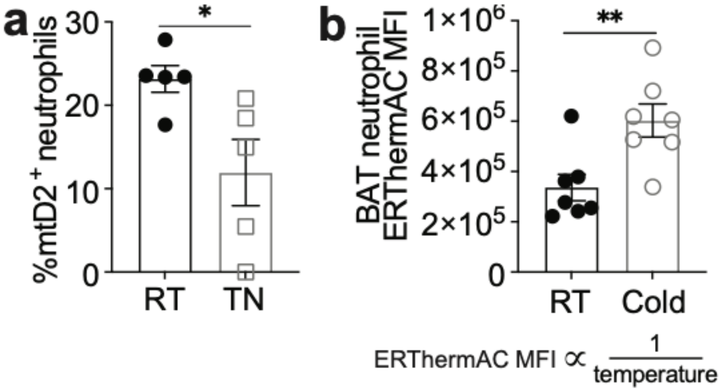


**Extended Data Figure 3. (a)** Percentage of neutrophils that contain adipocyte-derived mitochondria at RT (n=5) or after 5 days at thermoneutrality (30˚C, TN, n=5). (b) Flow cytometric analysis of BAT neutrophils from mice housed at RT (n=7) or after 24 hr of cold exposure (n=7) with the heat-sensitive dye ERThermAC. Student’s *t*-test (a-b), *p<0.05, **p<0.01, data accompany Figure 3.

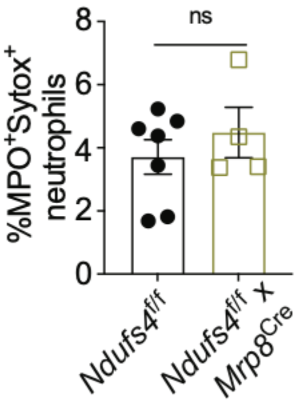


**Extended Data Figure 4.** Neutrophil-specific Complex I deficient mice (*Ndufs4*$^{f/f}$*Mrp8*$^{Cre}$, n=4-11) and littermate controls (*Ndufs4*$^{f/f}$, n=7-8) were exposed to cold for 24 hr and the percentage of MPO$^+$Sytox Orange$^+$ neutrophils in BAT was measured, data accompany Figure 3.

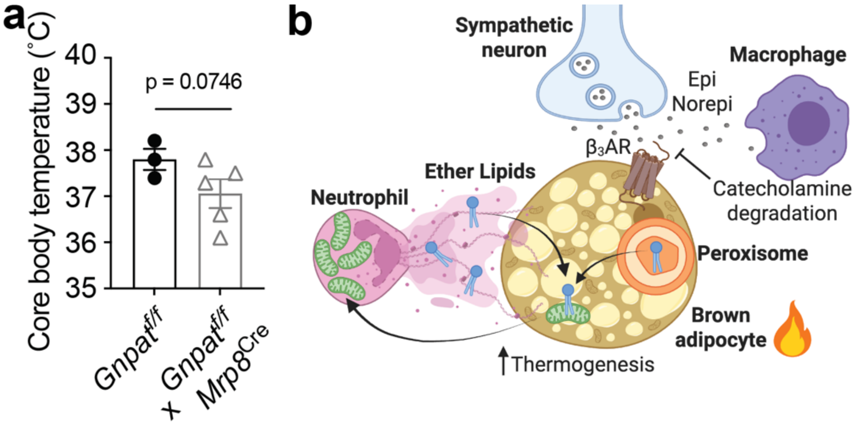


**Extended Data Figure 5. (a)** Neutrophil-specific GNPAT deficient mice ($Gnpat^{f/f}$ x $Mrp8^{Cre}$, n=5) and littermate controls ($Gnpat^{f/f}$, n=3) were challenged with cold. Core body temperature 24 hr after cold exposure. **(b)** Proposed model in which neutrophils deliver ether lipids to brown adipocytes via NET formation to support optimal cold defense, data accompany Figure 4.
